# Sequencing budget allocation for inferring gene regulatory networks from single-cell data

**DOI:** 10.64898/2026.12.07.771914

**Authors:** Krzysztof Łukasz, Aleksander Jankowski

**Affiliations:** Faculty of Mathematics, Informatics and Mechanics, University of Warsaw, Banacha 2, Warsaw, 02-097, Poland.

**Keywords:** gene regulatory networks, single-cell sequencing, experimental design, transcriptomics, multiomics

## Abstract

**Background:** The inference of gene regulatory networks (GRNs) from single-cell sequencing data is a fundamental challenge in systems biology. Such networks provide insights into cell identity and differentiation mechanisms. However, the high dimensionality and sparsity of single-cell sequencing data, coupled with financial constraints, necessitate optimized experimental designs. Here, we explore how different resource allocation strategies influence the quality of inferred networks. Specifically, we examine the trade-offs between sequencing depth, cell number, and the inclusion of chromatin accessibility data.

**Results:** Using the BEELINE benchmarking framework and functional reference networks derived from the STRING database, we evaluated the performance of several inference algorithms across diverse human single-cell transcriptomics datasets. We employed a simulation approach with a fixed total read count, systematically downsampling cells and reads to model realistic resource constraints. Our results demonstrate that inference accuracy is significantly more sensitive to sequencing depth than to sample size. In low-budget scenarios, strategy of sequencing fewer cells at high coverage consistently outperformed other approaches. Aggregation of cells into metacells did not lead to consistent improvement. Furthermore, contrary to our expectations, the integration of multi-omic chromatin accessibility data did not yield global performance improvements over expression-only methods.

**Conclusions:** Our observations suggest that prioritizing the quality of expression profiles over increasing cell throughput or additional data modality is the most beneficial strategy when designing experiments for GRN inference.

## 1 Background

Regulation of gene expression occurs at every step along the path from DNA to functional products. However, the primary point of control occurs at the transcriptional level, where transcription factors (TFs) and genomic regulatory elements govern the initiation and rate of transcription. This process is inherently stochastic, as transcription occurs in bursts whose frequency and amplitude depend on promoter architecture, chromatin state, and TF kinetics [1]. Molecular interactions between DNA, RNA and proteins collectively establish the regulatory logic that controls gene expression and ultimately determines cell fate, identity, and dynamic cellular responses.

To formalize these complex interactions, gene regulatory networks (GRNs) model them as graphs, where nodes represent molecular entities such as TFs, non-coding RNAs, and target genes, while edges represent regulatory relationships. Edges may be weighted, to represent the strength or confidence of the interaction, signed, distinguishing between activating (positive) and repressing (negative) effects, and directed, to indicate the flow of regulation from a regulator to its target. Causality is not easily determined, although can be inferred by appropriate data or experimental design (e.g. perturbation studies, time-series analysis, or causal inference frameworks). Ideally, an edge corresponds to a direct regulatory relationship rather than an indirect association [2].

With the rise of systems biology, reconstructing large-scale GRNs has become a major objective, supported by advances in high-throughput experimental techniques and computational approaches. However, reconstruction of these networks remains a challenge. The inherent complexity of the system, presence of noise, dynamic nature of gene regulation, and limited biological knowledge all pose obstacles on the way to accurate prediction. Traditionally, GRNs were either compiled from experimentally validated regulatory interactions or inferred *de novo* from gene co-expression patterns in bulk transcriptomic data [3]. The latter methods typically assume that genes with similar expression profiles are likely to participate in shared regulatory programs (“guilt by association” principle). Consequently, most such approaches are grounded in pairwise measures of statistical dependence, such as correlation or mutual information, to identify potential regulatory interactions.

Beyond transcriptomic data, other regulatory modalities can enhance GRN inference by providing additional layers of information. Direct TF binding assays (e.g. ChIP-seq, CUT&Tag) enable the construction of GRNs by linking TF binding sites to putative target genes. However, profiling TF binding remains costly, is constrained by availability of high-quality antibodies, and often relies on assigning binding events to the nearest gene, which can overlook distal regulatory interactions [3]. Alternatively, chromatin accessibility techniques such as Assay for Transposase-Accessible Chromatin using sequencing (ATAC-seq) can be used to infer active *cis*-regulatory elements, followed by prediction of bound TFs based on motif matching and linking the regulatory elements to target genes based on genomic proximity or known enhancer-promoter interactions. However, analyses using bulk multi-omic approaches remain limited by population-level averaging, which masks cell-type-specific regulatory dynamics and cellular heterogeneity [4].

The advent of single-cell (sc) technologies has provided new types of data to overcome the limitations of GRN inference from bulk data. While single-cell approaches share core principles with their bulk predecessors, they provide measurements at the level of individual cells, and multi-omic single-cell methods can capture multiple molecular modalities from the same cell. These approaches offer a high-resolution view of the cellular and molecular landscape within tissues, revealing heterogeneity that bulk sequencing methods cannot capture. GRN reconstruction methods applied to single-cell data enable the inference of cell type-specific TF-gene interactions, as well as the dynamic regulatory changes that occur across developmental processes or different biological conditions [4]. A variety of computational methods have been developed to infer gene regulatory networks from omics data, each with different assumptions, input requirements, and modeling strategies.

The goal of this study is to determine how to most effectively allocate limited resources when designing single-cell sequencing experiments for GRN inference. This includes answering practical questions such as: How deeply should we sequence each cell? How many cells should we profile? Should we invest in additional modalities like ATAC-seq alongside RNA-seq? In this study, we evaluate how sequencing budget allocation, defined primarily by the number of profiled cells and the sequencing depth per cell, influences the quality of GRN inference. By addressing the existing trade-offs, we aim to guide more informed and cost-effective experimental strategies for reconstructing GRNs from single-cell data.

To ensure methodological consistency and fair comparison across experimental conditions, we built our workflow around the BEELINE framework [5], which provides a standardized protocol for constructing reference networks, defining evaluation criteria, and assessing GRN inference methods. Our analysis integrates cell subsampling, read downsampling, and cell aggregation scenarios, allowing us to mimic a range of realistic experimental designs under limited sequencing resources.

## 2 Methods

### 2.1 Benchmarking framework

The BEELINE framework [5] consists of three core components: (1) curated single-cell datasets, (2) corresponding reference networks, or “gold standards,” and (3) a standardized evaluation pipeline. The first two components are described in the next subsections.

The field of GRN inference is populated by dozens of computational methods, each built on different assumptions and algorithmic principles (e.g. correlation-based, regression-based, information-theoretic). The BEELINE study itself provides a benchmark of 12 distinct methods. In our study, we focused on a subset of these methods based on their strong performance in the BEELINE benchmark and their widespread adoption, namely GENIE3 [6], GRNBoost2 [7] and PIDC [8]. In our initial results (Fig. 1), we also performed a preliminary evaluation of other methods implemented in BEELINE, namely SCODE [9], SINCERITIES [10], and ppcor [11]. These methods showed substantially lower performance and were therefore excluded from the further analyses. We also extended the existing framework to evaluate multi-modal GRN inference methods, namely CellOracle [12], SCENIC+ [13], along with its earlier version SCENIC [14], and LINGER [15].

**Fig. 1.**
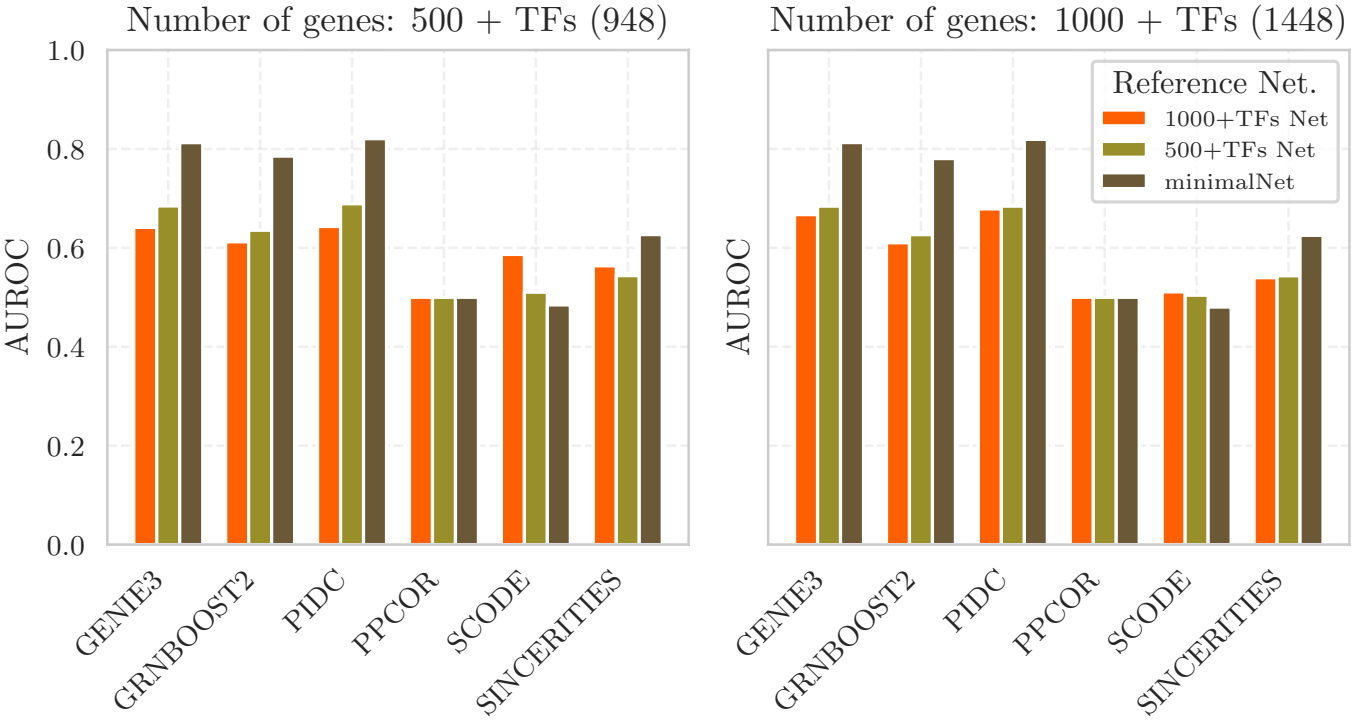
Comparison of GRN inference methods based on networks inferred from hHep data. Networks were inferred based on the expression of 500 (left) and 1,000 (right) most variable genes, plus highly variable transcription factors. Evaluation was performed against three reference networks: 1000+TFs Net, 500+TFs Net (STRING subsets induced by 1,000 or 500 most variable genes plus highly variable transcription factors), and minimalNet (induced by 100 most variable genes only). Performance of the compared methods (GENIE3, GRNBoost2, PIDC, ppcor, SCODE and SINCERITIES) is shown as AUROC scores.

To address dependency requirements of each tool, we employed an environment isolation strategy using package manager Conda (v25.9.1, https://docs.conda.io/). The core expression-based methods (GENIE3, GRNBoost2, PIDC) were executed within the standardized BEELINE (v1.0) framework. Other GRN inference methods and tools were deployed in dedicated, isolated Conda environments to satisfy their specific library dependencies. Specific versions used were: CellOracle (v0.20.0), SCENIC+ (v1.0a1), pySCENIC (v0.12.1), LINGER (v1.97), SEACells (v0.3.3). To integrate new methods into a unified pipeline, we developed custom Python wrappers that managed data input/output standardization, allowing methods with different requirements to be evaluated against the common BEELINE scoring metrics.

### 2.2 Single-cell datasets

This study makes use of several publicly available single-cell datasets that provide complementary perspectives on transcriptional regulation and chromatin accessibility. These datasets represent two different snapshots of transcriptional regulation: differentiation trajectories (dynamic) versus distinct cell types (static), and provide single-modality (RNA) or multi-modality (RNA+ATAC) signal. Together, these datasets allow us to systematically explore how sequencing budget allocation influences the recovery of biological structure and the inference of GRNs. Below is a short description of the datasets we used.

#### hHep (human hepatocyte differentiation)

One of the most popular datasets used for benchmarking comes from Camp et al. [16]. It captures the transcriptomic landscape of human induced pluripotent stem cells (iPSCs) differentiating into hepatocyte-like cells. A total of 425 single-cell transcriptomes were sequenced using the Fluidigm C1 platform, across multiple time points during differentiation. It was included in the original BEELINE framework.

#### Kim23 (human liver organoids)

To compare how advances in sequencing technologies and the increasing volume of generated data impact GRN inference, we selected data from a tissue type similar to hHep. For this purpose, we used the dataset provided in Kim et al. [17]. The study also used expandable human liver organoids generated from induced pluripotent stem cells. Organoids were cultured in two main conditions: Hepatic Medium (HM), expandable condition used for maintenance, and Differentiation Medium (DM), more differentiated condition applied to induce further maturation. The dataset consists of single-cell RNA-seq and single-cell ATAC-seq profiles generated from the same biological sample through independent experiments. Because the two modalities were not measured in the same cells, it is not a multiome dataset in the strict sense. Instead, it represents two parallel assays that provide matched population-level transcriptomic and chromatin accessibility information. For our benchmarking, we focused on a single biological replicate of the HM condition (Kim23-hm1), consisting of 9,988 sequenced nuclei for RNA-seq and 7,628 nuclei for ATAC-seq.

#### Buenrostro18 (hematopoietic differentiation)

To assess performance in a well-studied developmental system distinct from the liver, we utilized the dataset from Buenrostro et al. [18], describing the differentiation of human hematopoietic stem cells (HSCs) into various blood lineages. It represents a classic “branching” trajectory where multipotent progenitors decide between myeloid, erythroid, and lymphoid fates. Like hHep, this dataset provides full-length transcript coverage and high sensitivity. Cells were FACS-sorted and sequenced using the Smart-seq2 protocol. The total number of the sequenced cells was 14,432 for scRNA-seq and 2,034 for scATAC-seq. Again, the two modalities were not measured in the same cells.

#### PBMC10k (peripheral blood mononuclear cells)

To evaluate multi-omic inference strategies in a fully integrated setting, we utilized the “PBMC from a Healthy Donor – Granulocytes Removed Through Cell Sorting (10k)” dataset provided by 10x Genomics, available at https://www.10xgenomics.com/resources/datasets. Unlike the previous two datasets, where RNA and ATAC data came from different cells, this dataset was generated using the Chromium Single Cell Multiome ATAC + Gene Expression technology. This platform allows for simultaneous profiling of chromatin accessibility and gene expression within the same biological nucleus, establishing a direct cell-specific link between the epigenetic landscape and transcriptional output.

Biologically, this dataset represents a highly heterogeneous mixture of fully differentiated immune cell types, including T-cells, B-cells, monocytes, and NK cells, rather than a continuous developmental trajectory. This allows us to test the ability of motif-informed algorithms to resolve cell-type-specific regulatory networks in a system defined by discrete, stable clusters rather than pseudotemporal gradients. The dataset contains 11,898 joint profiles, providing a robust test case for high-throughput multiomic integration.

### 2.3 Single-cell data preprocessing

Count matrices for the Kim23, Buenrostro18 and PBMC10k datasets were subject to quality control preprocessing based on the following per-cell metrics: the number of genes detected per cell (*n_genes_by_counts*), the total UMI count per cell (*total_counts*), and the percentage of mitochondrial counts (*pct_counts_mt*). For Kim23, we retained cells with at least 1200 detected genes and 100 total counts, and with at most 25% mitochondrial counts, and kept only genes detected in at least 10 cells. For PBMC10k, we retained cells with at least 200 detected genes, at most 12,500 total counts, and less than 20% mitochondrial counts, and kept genes detected in at least 20 cells. Buenrostro18 data were preprocessed by the original authors, so we only additionally required *pct_counts_mt* < 5%.

To simulate different resource allocation strategies, the full quality-controlled datasets were downsampled. This involved both cell subsampling, where a specified number of cells was drawn uniformly at random, and read downsampling. To simulate shallower sequencing, the sequencing read counts for the selected cells were downsampled by drawing the new count for each gene from a binomial distribution *B*(*n, p*), where *n* is the original count and *p* is the desired proportion of reads to retain (e.g. *p* = 0.7 for 70% depth).

Under the fixed-budget simulations, the total read count is held constant, necessitating a direct trade-off between the number of sequenced cells and the depth per cell. We defined four budget tiers based on the total counts in the dataset: Nano (10%), Low (25%), Medium (50%), and High (75%). Within each tier, we defined an experimental strategy parameter *s ∈* [0, 1] to represent the allocation preference. The lower bound, Depth-First (*s* = 0), minimizes the cell count to maximize read depth per cell (up to the original sequencing levels), while the upper bound, Cells-First (*s* = 1), maximizes the cell count at the expense of read depth. Intermediate strategies were simulated by sampling random subsets of cells and applying binomial thinning to their counts.

Finally, the Kim23, Buenrostro18 and PBMC10k datasets were subject to standard single-cell preprocessing using scanpy [19]. For each scRNA-seq count matrix, this included library size normalization (to 10,000 counts per cell), log-transformation, and identification of highly variable genes (HVGs). The resulting expression matrix was used as input for the selected GRN inference methods.

### 2.4 Reference networks (gold standards)

A fundamental challenge in GRN inference is the lack of a complete, universally true network for validation. BEELINE addresses this by constructing reference networks from high-confidence, experimentally validated or literature-curated interaction databases. In our study, we used reference networks derived from the STRING database (v12.0) of functional interactions [20]. STRING aggregates known and predicted protein-protein interactions, including both direct (physical) and indirect (functional) associations. It is crucial to acknowledge that these reference networks are inherently incomplete and contain a mixture of regulatory types (e.g. protein-protein, metabolic), not just the TF-gene interactions we aim to infer.

While the original BEELINE framework relied on earlier versions of the database (v10.5 / v11), we opted for the most recent release to ensure our ground truth reflects the current state of knowledge. STRING v12.0 integrates new data points from recent high-throughput human studies and improved text-mining of the biomedical literature. We retained only interactions with a combined score *>* 700, corresponding to high-confidence associations. The resulting network comprised 472,000 interactions.

GRN inference from single-cell transcriptomic data is typically performed not on the entire genome, but on a subset of genes, such as the highly variable genes (HVGs) in terms of their expression. It would be unfair to penalize an algorithm for failing to find an edge if one of the genes incident to this edge was not provided as input. Therefore, in the BEELINE framework, for each inference task the evaluation is restricted to a specific evaluation universe. This universe is defined as the intersection of genes present in both the inference input (e.g. top HVGs) and the reference network. The gold standard is subsetted to this universe, and all metrics are calculated only on the potential edges within this common set of genes.

To extend the search space of the inference algorithms to include all biologically plausible regulators, BEELINE authors utilized a curated list of 1,563 human TFs that we also adopted. This reference list was compiled from multiple high-confidence databases of regulatory interactions, ensuring that candidate regulators have prior functional evidence. Following the BEELINE approach, in most evaluation tasks we considered the 1000+TFs set of genes, consisting of 1,000 most variable genes plus all the curated TFs that were among HVGs. Initial evaluation in Fig. 1 also included a smaller 500+TFs set of genes, as well as “minimal” set consisting of only 100 most variable genes. Multi-omics evaluation in Fig. 4 used a broader 2000+TFs set of genes to account for additional constraints imposed by chromatin accessibility.

### 2.5 Evaluation metrics

In general, GRN inference methods do not output a binary network. Instead, they either produce a ranked list of all possible regulatory edges, ordered from most confident to least confident, or return a subset of interactions that passed some threshold to be considered an edge with a corresponding numerical values representing the method’s confidence. To evaluate the quality of this ranking, BEELINE employs two primary metrics used for binary classification problems: the Area Under the Receiver Operating Characteristic curve (AUROC) and the Area Under the Precision-Recall curve (AUPR).

An AUROC of 1.0 represents a perfect classifier, while an AUROC of 0.5 represents a classifier that is no better than random guessing. This metric is robust and widely used, and it is the primary metric used in our analyses. We noted that gene regulatory networks are sparse, meaning that the negative edges vastly outnumber the positive edges. In such highly imbalanced datasets, AUPR is considered a more informative metric in these scenarios because it does not depend on the number of true negatives and is more sensitive to the performance at the top of the ranked list.

One limitation of the raw AUPR score is that, unlike AUROC, its random baseline value varies depending on the sparsity of the network; specifically, it equals the background density of positives in the evaluation universe. This makes it difficult to compare AUPR values across different datasets or biological contexts where the network density might differ. To address this, we utilize the AUPR Ratio, which normalizes the AUPR against the random baseline:

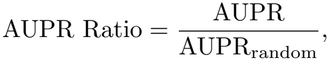

where AUPR_random_ represents the network density, i.e. proportion of true edges in the total set of possible edges within the evaluation universe. An AUPR Ratio of 1.0 indicates performance equivalent to random guessing, while a value greater than 1.0 indicates that the model is successfully enriching for true regulatory interactions.

While AUROC and AUPR measure global performance across the entire ranked list, in practical applications the accuracy of the most confident predictions is prioritized. To capture this, we follow BEELINE framework and calculate Early Precision (EP), also called Precision@*K*, defined as the fraction of true positives among the top *K* edges, where *K* is set to the number of true edges in the ground truth network.

To ensure comparability across datasets with varying sparsity, we also calculate Early Precision Ratio (EPR). This metric normalizes the Early Precision against the random baseline value, which is again the network density:

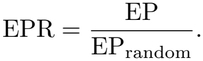

An EPR value greater than 1.0 signifies that the algorithm’s top-ranked predictions are enriched for true regulatory edges compared to a random selection. This metric is particularly critical for assessing a method’s utility in generating high-confidence candidates for downstream analysis.

### 2.6 Cell aggregation into metacells

We evaluated whether computational aggregation of transcriptionally similar cells into metacells could mitigate the sparsity issues associated with low sequencing depth. Two distinct aggregation algorithms were used: K-Means, a geometric approach grouping cells based on Euclidean distance in PCA space, and SEACells [21], a manifold-aware method utilizing archetype analysis to strictly preserve biological phenotypes. More specifically, K-Means algorithm implemented in scikit-learn [22] was applied to 50 first principal components of the expression matrix. To determine the optimal level of aggregation, we varied the granularity parameter *k* (the average number of cells per metacell). This allowed us to assess the trade-off between the denoising benefits of high aggregation (high *k*) and the retention of biological resolution (low *k*).

## 3 Results

### 3.1 Initial comparison of selected methods

While a comprehensive evaluation of GRN inference methods was not the primary focus of this work, we performed a limited comparison of selected algorithms to assess their suitability for downstream applications. To guide this selection, we referred to the BEELINE benchmark study [5], which offers a standardized comparison of GRN inference methods across datasets and metrics. We selected six representative methods from this benchmark for an initial comparison: GENIE3 [6], GRNBoost2 [7], PIDC [8], SCODE [9], SINCERITIES [10], and ppcor [11]. This group includes methods with diverse algorithmic strategies: tree-based regression (GENIE3 and GRNBoost2), information-theoretic (PIDC), ordinary differential equations (SCODE), ridge regression of temporal distance distributions (SINCERITIES) and partial correlation (ppcor). Although our primary focus is on inferring static networks (a task suited for methods like GENIE3, GRNBoost2, PIDC, and ppcor), we also included methods that are designed to leverage pseudotime or time-series data (SCODE and SINCERITIES). We included the latter group to provide a comprehensive baseline, as the hHep dataset used for evaluation covers multiple time points along human hepatocyte differentiation.

We first benchmarked these six methods on the hHep dataset, using two gene sets (500+TFs and 1000+TFs) and evaluating the results against three different reference networks, as shown in Fig. 1. Methods such as GENIE3, GRNBoost2 and PIDC demonstrated consistently higher performance, achieving higher Area Under the ROC curve (AUROC) values regardless of network size or reference standard. It is important to note that while performance appeared generally higher on the minimalNet reference (only 100 most variable genes), this network represents a highly simplified subset that trivializes the inference task, proving it an insufficient benchmark. Therefore, we prioritized performance on the larger, more complex reference standards for our evaluation. In contrast, methods such as ppcor, SCODE and SINCERITIES performed substantially worse across evaluation scenarios. For this reason, they were excluded from further analysis.

As discussed in Section 2.5, AUPR is often considered a more relevant metric for GRN inference than AUROC, due to the extreme class imbalance of the data. We therefore also evaluated performance using AUPR. As anticipated, the absolute AUPR values are substantially lower than the AUROC scores (e.g. 0.05-0.1 for best performing methods on dataset-specific networks). These seemingly low scores are not a sign of poor performance, but rather an expected and direct consequence of the sparsity of the gold-standard network. In a highly sparse network where the fraction of true positive edges might be very small, the AUPR for a random classifier is equal to this fraction. To account for this low baseline, the BEELINE authors and others often use AUPR Ratio, calculated as the observed AUPR divided by the random baseline. The scores achieved by our top methods represent an approximately 3- to 6-fold improvement over the random baseline, confirming their predictive power.

What is most important for our purposes is that the relative ranking of the methods remains identical to the AUROC analysis: GENIE3, GRNBoost2, and PIDC are clearly performing better, while the other three methods perform at or near the random baseline. This consistency across both metrics gives us high confidence in our method selection. Also, based on the preliminary analysis, we decided that AUROC is the most suitable primary metric. It is more stable and interpretative, its 0.5 baseline is intuitive and constant, and it provides a clearer signal for comparing experimental strategies.

### 3.2 Effect of cell number and sequencing depth

To test how resource limitations affect GRN inference, we designed an experiment to independently assess the impact of reducing cell numbers and sequencing depth per cell. This way we can mimic how a biological experiment would perform if fewer cells were sequenced or if each cell was sequenced more shallowly. We systematically downsampled the full Kim23 dataset (7,652 cells post filtering, on average 9,432 reads per cell) by retaining a certain percentage of the original cells (from 10% to 100%) and, for each of these subsets, retaining a certain percentage of the original reads (from 10% to 100%). For each scenario, a GRN was inferred, and its accuracy was evaluated against the reference network.

The results of this experiment on the Kim23 dataset, visualized for the PIDC method in Fig. 2a, reveal that performance is far more sensitive to a reduction in sequencing depth per cell (% Reads) than to a reduction in the number of cells (% Cells). This is most evident in the edge case of reducing sequencing depth while keeping 100% of the cells (Fig. 2b), where a steep decline in performance is observed, and AUROC score drops from a high of 0.79 with 100% of reads to approximately 0.63 with only 10% of reads. In contrast, reducing the number of cells while keeping their sequencing depth shows a much more resilient performance profile (Fig. 2c), with the AUROC score only dropping from 0.79 to about 0.75, even with just 10% of the original cells.

**Fig. 2.**
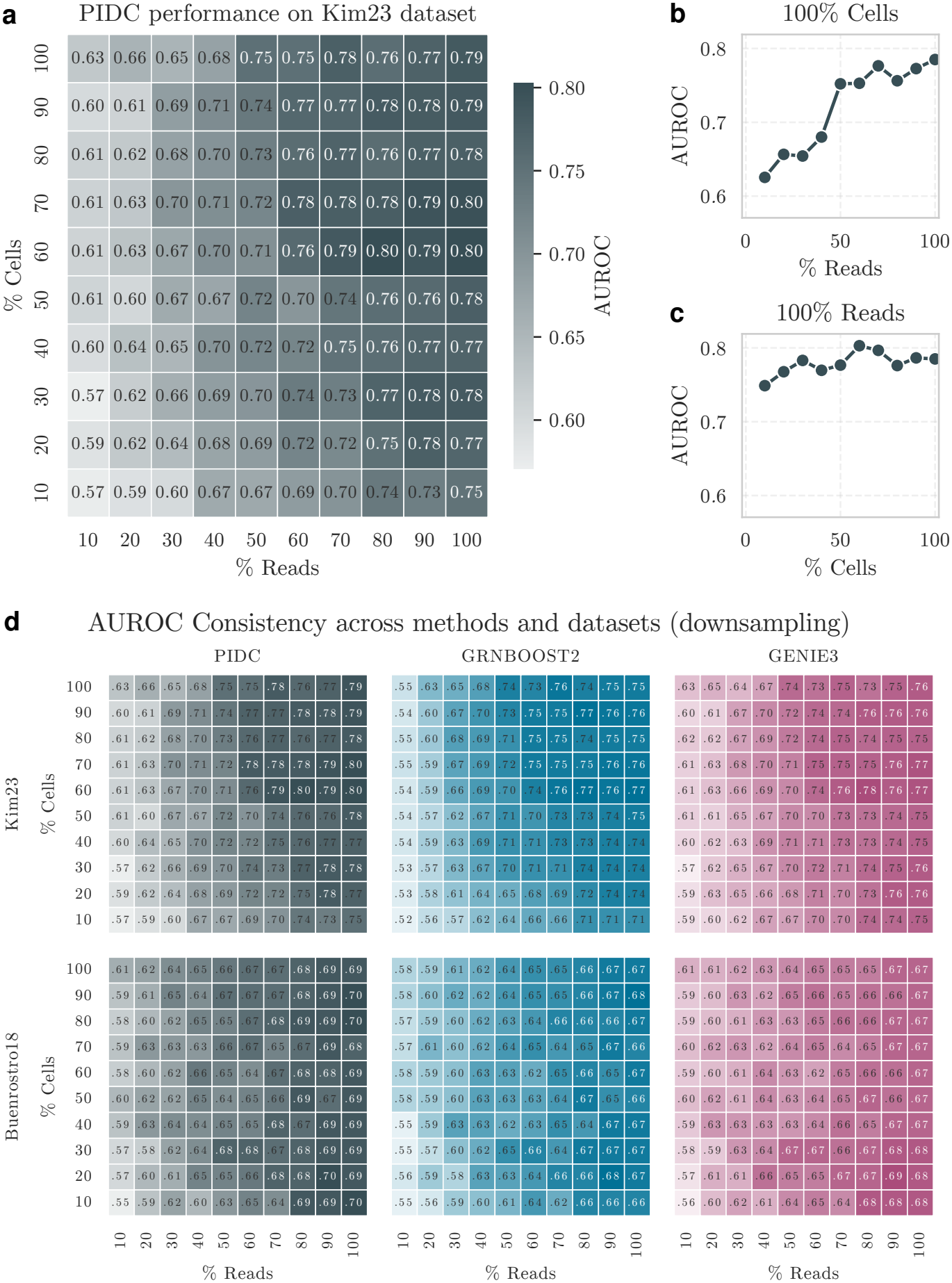
Effect of reads and cells downsampling on performance. **(a)** Performance of PIDC on downsampled Kim23 dataset. AUROC scores shown for each combination of fraction of sequencing reads and fraction of cells. **(b)** AUROC scores for downsampling sequencing reads at 100% cells. **(c)** AUROC scores for downsampling cells at 100% reads. **(d)** AUROC scores for downsampling across datasets (Kim23 and Buenrostro18, rows) and GRN inference methods (PIDC, GRNBoost2 and GENIE3, columns).

This stark difference suggest that a smaller sample of high-quality, deeply sequenced cells is substantially more valuable for GRN inference than a large sample of low-quality, shallowly sequenced cells. For instance, an experiment with only 30% of the cells but 100% of the reads per cell (AUROC *≈* 0.78) is far superior to one with 100% of the cells but only 30% of the reads (AUROC *≈* 0.65). The heatmap in Fig. 2a shows that to achieve a high AUROC score (*>* 0.75), a sequencing depth of at least 60-70% is required, whereas a high score can still be achieved with as few as 20-30% of the total cells.

To determine whether the preference for sequencing depth is a specific trait of the PIDC algorithm or a global property of GRN inference, we extended our evaluation to include a second dataset (Buenrostro18, which characterizes continuous hematopoietic differentiation) and across three selected inference methods (PIDC, GRNBoost2 and GENIE3). The results, summarized in Fig. 2d, demonstrate that the trends observed in the initial experiment are general. Across all six scenarios (2 datasets *×* 3 methods), the performance landscapes are generally similar. We consistently observe that AUROC scores are maintained despite severe reductions in cell count (moving top-to-bottom), contrasted with their degradation with the loss of read depth per cell (moving right-to-left). Notably, this pattern holds regardless of the underlying framework of the inference method. While PIDC (information-theoretic) and GENIE3/GRNBoost2 (random forest-based) utilize fundamentally different statistical approaches to detect gene associations, they are all critically dependent on the quality of the expression profiles rather than the quantity of profiles observed.

### 3.3 Fixed-budget sequencing strategies

The observation that performance of GRN inference depends more heavily on sequencing depth than the number of cells raises the question of how to optimize this trade-offs under a fixed-budget scenario, where the total number of reads remains constant. To systematically investigate this trade-off, we designed a downsampling strategy based on a fixed-budget simulation. We performed these simulations across four distinct budget tiers relative to the total dataset: Nano (10% of total reads), Low (25%), Medium (50%) and High (75%). Within each tier, total read budget was held constant while an experimental strategy parameter *s ∈* [0, 1] dictated the trade-off between cell count and sequencing depth between two allocation extremes: *s* = 0 (Depth-First, sequencing randomly sampled cells at full sequencing depth until the budget is exhausted) and *s* = 1 (Cells-First, distributing the budget across all available cells at shallow depth). For each intermediate strategy point, cells were randomly sampled and reads proportionally downsampled to match the fixed budget (Fig. 3a).

**Fig. 3.**
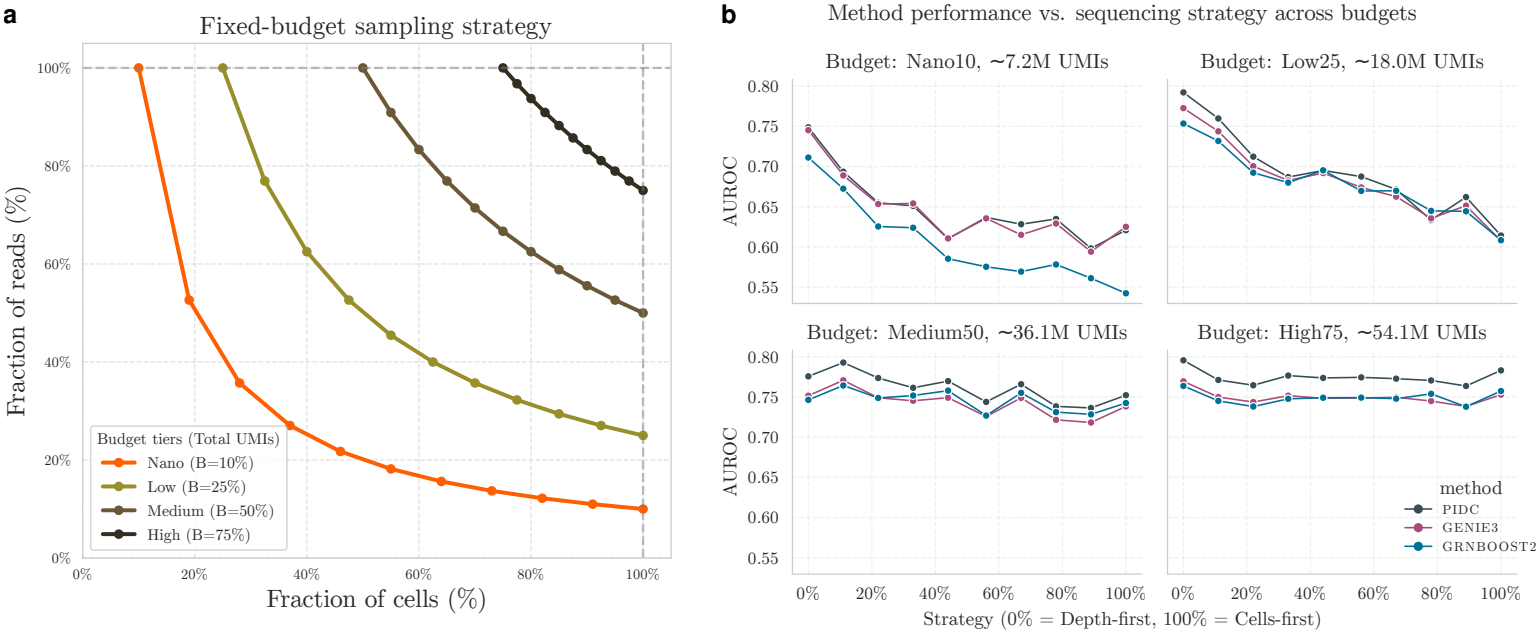
Fixed-budget downsampling strategy and performance. **(a)** Fraction of cells (x-axis) and fraction of reads (y-axis) for each budget tier (color). Sampling points for each tier (two at edge cases and nine intermediate) are indicated by dots. **(b)** AUROC scores for GRN inference on the Kim23 dataset, shown separately for each budget tier (subpanel) and sampling point (x-axis). Results for three inference methods (PIDC, GENIE3 and GRNBoost2) are shown.

For every budget tier, the relationship between strategy and performance forms a distinct curve demonstrating that the optimal approach to budget allocation is highly conditional on the available resources (Fig. 3b). Under the High (75%) budget tier, representing a well-resourced experiment with approximately 54 million reads, all methods deliver strong and relatively stable performance. PIDC consistently achieves the highest AUROC scores, establishing itself as the top-performing method when the budget is not a major constraint. In the Medium (50%, approximately 36 million reads) budget tier, the trade-offs become more apparent. PIDC again shows the best performance, but by a smaller margain. However, as the strategy shifts towards prioritizing more cells (100% strategy), the performance of all methods declines more noticeably than in the high-budget scenario. The results are also less stable and possibly subject to random variation.

At Low (25%, approximately 18 million reads) budget tier, the performance of all methods becomes highly sensitive to the experimental strategy. The optimal approach is clearly a Depth-First (0%) strategy, where all three methods achieve their peak performance. As the strategy shifts towards a Cells-First approach, there is a dramatic drop in performance for all methods, with AUROC scores plummeting from 0.75-0.80 to around 0.60 at the 100% strategy mark. In the most budget-constrained scenario, Nano (10%, approximately 7 million reads), the overall performance is significantly lower. The trends observed in the low-budget setting are even more exaggerated here, with severe drop of performance as the strategy moves from Depth-First approach towards Cells-First. Notably, GRNBoost2 performance particularly deteriorates in this scenario, with AUROC score dropping to nearly 0.54 at the 100% strategy mark. Taken together, these results show that with a limited budget, the most effective strategy is to maximize sequencing depth (Depth-First).

### 3.4 Evaluation of multi-omic strategies

The GRN inference methods evaluated so far are solely based on transcriptomic inputs. A separate class of algorithms attempts to anchor GRN inference in prior biological knowledge, ranging from static motif databases to cell-specific chromatin accessibility. CellOracle [12] was selected as a primary representative due to its widespread adoption and its accessible implementation distinguishing it from other multi-modal GRN inference algorithms. Our objective was to determine whether incorporating genomic sequence information and chromatin accessibility data improves performance against the STRING ground truth, justifying higher experimental and sequencing cost. Previously used Kim23 (liver organoid) and Buenrostro18 (hematopoietic differentiation) datasets, representing distinct biological contexts, were used for this comparison.

We first assessed CellOracle in its base configuration. In this mode, the algorithm constructs a “base GRN” by scanning the genome for TF binding motifs at promoter regions and then uses the scRNA-seq data to refine these connections. Next, we constructed a dataset-specific base GRN using ATAC-seq data coming from the same biological replicate as expression data. Results of this evaluation are summarized in Fig. 4a and Table 1. In comparison to the expression-based baselines, CellOracle demonstrated consistent and significant performance loss across both datasets. When assessing performance using AUROC, both variants of CellOracle show poor results across datasets. On Kim23, AUROC scores are 0.506 for the single-modality version and 0.510 for the multi-modal version, while on Buenrostro18, they are 0.511 and 0.511, respectively. These values are only slightly above random, and considerably lower than those obtained by established methods such as GENIE3, GRNBoost2, or PIDC.

**Fig. 4.**
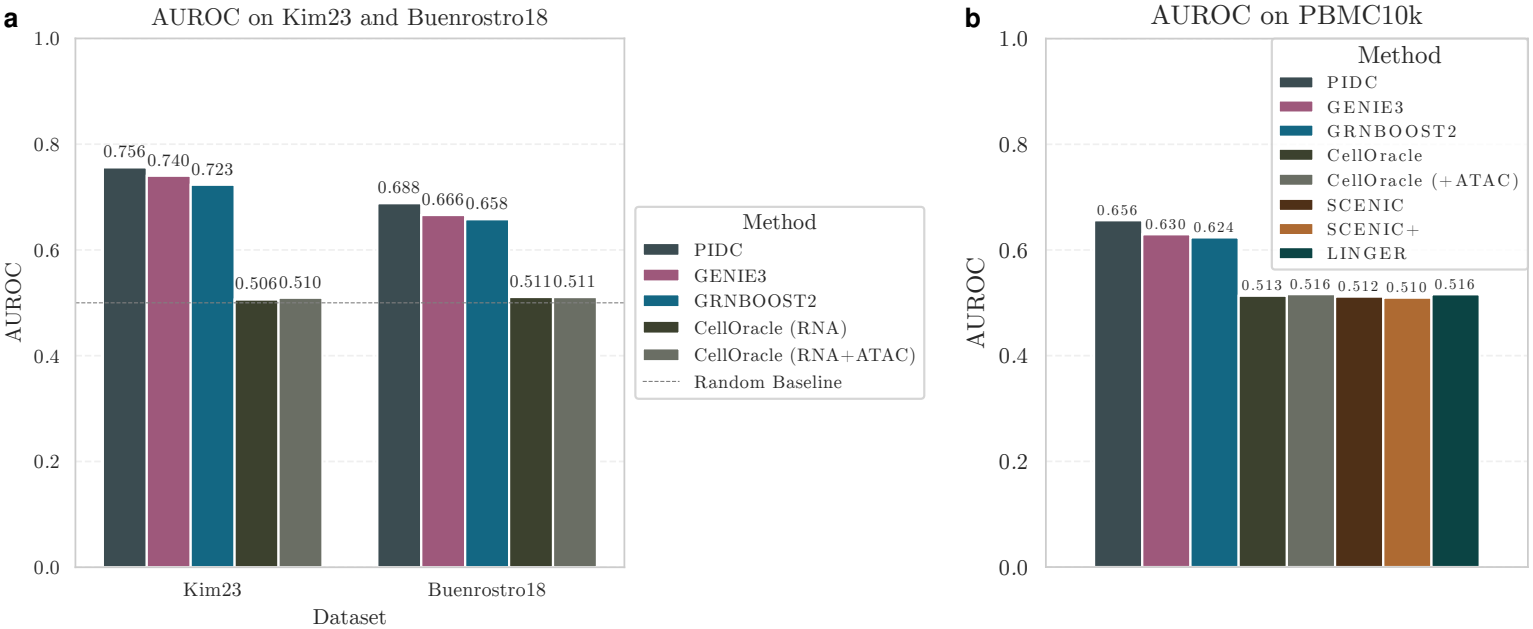
Performance of multi-omic methods. **(a)** AUROC scores for GRN inference methods on the Kim23 and Buenrostro18 datasets. The expression-only baselines are maintained, while the motif-informed method (CellOracle) consistently performs near the random baseline. **(b)** AUROC scores for GRN inference methods on the PBMC10k dataset. Near-random scores are observed for the multi-omic methods.

**Table 1.** AUPR Ratio (AUPRR) and Early Precision Ratio (EPR) for the evaluated multi-omics datasets. For Kim23 and Buenrostro18 datasets, scATAC-seq modality originated from the same sample as RNA-seq, but from different cells. PBMC10k dataset contained paired multi-omics data (scRNA-seq and scATAC-seq from the same nuclei).

|  | Kim23 |  | Buenrostro18 |  | PBMC10k |  |
|  | AUPRR | EPR | AUPRR | EPR | AUPRR | EPR |
|---|---|---|---|---|---|---|
| GENIE3 | 10.57 | 20.62 | 8.42 | 18.56 | 5.61 | 12.11 |
| GRNBoost2 | 8.23 | 16.57 | 7.12 | 16.21 | 4.84 | 11.28 |
| PIDC | 20.92 | 47.32 | 9.05 | 25.20 | 5.71 | 13.60 |
| CellOracle (RNA) | 1.09 | 2.27 | 1.17 | 3.46 | 1.22 | 3.24 |
| CellOracle (RNA+ATAC) | 1.12 | 2.49 | 1.17 | 3.84 | 1.30 | 3.62 |
| SCENIC |  |  |  |  | 1.37 | 5.95 |
| SCENIC+ |  |  |  |  | 1.27 | 7.48 |
| LINGER |  |  |  |  | 1.20 | 3.34 |

This limited performance could possibly be explained by the characteristics of networks returned by CellOracle. The method is designed to produce small, conservative networks capturing only the strongest regulatory interactions. However, evaluation using precision-oriented metrics does not substantially improve this picture. AUPR ratios and Early Precision Ratios (EPR) remain low across datasets, for instance, EPR on Kim23 is 2.27 (RNA) and 2.49 (RNA+ATAC), and on Buenrostro18, 3.46 and 3.84. These results indicate that even among the top-ranked edges, CellOracle recovers few true positives. Although the inclusion of ATAC information leads to a slight increase in performance, the improvement is marginal.

We hypothesize that while this design leads to sparse predictions that poorly overlap with the full reference networks, resulting in low AUROC and precision metrics, it might be useful for highlighting the most confident edges. In this sense, CellOracle’s outputs may still potentially be valuable for focused downstream analysis of high-confidence interactions. Nonetheless, they do not perform well when evaluated against the STRING benchmark.

We further expanded our benchmark to the PBMC10k dataset, which is a paired 10x Multiome data (simultaneous profiling of scRNA-seq and scATAC-seq from the same nuclei), and represents a mixture of fully differentiated immune cell types. This dataset provides an additional biological context and allows us to evaluate other methods that rely on multi-omic data, namely SCENIC+ [13], its earlier version SCENIC [14] tailored to transcriptomic input, as well as LINGER [15], alongside the previously analyzed CellOracle configurations. We hypothesized that the cell-level chromatin landscapes of these cell populations might provide a more favorable setting for the considered inference methods. However, consistent with our observations in the Kim23 and Buenrostro18 datasets, the AUROC scores for those newer methods remain close to random (Fig. 4b). For CellOracle, AUROC on PBMC10k reaches only 0.513 (RNA-only) and 0.516 (RNA+ATAC), indicating a practically negligible improvement when incorporating chromatin accessibility. SCENIC+ and SCENIC show similarly modest AUROC scores around 0.51. These results mirror the earlier trend: integrating motif priors or ATAC-seq information does not translate into improved global ranking performance, especially when compared to expression-based baselines such as GENIE3 (AUROC of 0.63).

A similar pattern emerges in the AUPR Ratio results (Table 1). CellOracle achieves only slight enrichment over random expectations (AUPRR 1.22–1.30), with the RNA+ATAC variant improving by approximately 6%. Other multi-omic methods, such as SCENIC+, remain within a similar range. The only metric in which multi-omic strategies show a clearer benefit is the Early Precision Ratio (EPR). While CellOracle again underperforms (EPR 3.24–3.62), SCENIC+ achieves substantially higher EPR values (5.95–7.48). Although still considerably lower than expression-based baselines (e.g. 12.11 for GENIE3), this behavior indicates that SCENIC+ is better able to prioritize a subset of high-confidence edges. This suggests that multi-omic integration may offer value primarily in the top-ranked portion of the edge list, despite weak global performance.

### 3.5 Effect of cell aggregation into metacells

Transitioning from bulk analysis to single-cell resolution inherently introduces a significant increase in data sparsity, which can be addressed with pseudobulking. This approach reduces technical noise by grouping cells, often by cell type, and pooling signals from each group, which improves statistical power for differential gene expression or chromatin accessibility analyses. However, pseudobulk loses the single-cell resolution, making it difficult to capture rare cell types or intermediate states and dynamic relations between them [23]. Another common strategy to address the challenges of data sparsity and noise in scRNA-seq data is to aggregate cells into *metacells*. This approach creates average expression profiles for small, homogeneous groups of cells, which can potentially denoise the data, reduce computational burden, and improve the accuracy of downstream analyses such as GRN inference. To investigate this, we compared the performance of GRNs inferred from cell-aggregated data against a baseline of networks inferred from the full single-cell dataset.

We evaluated two distinct metacell generation approaches: a standard K-Means clustering algorithm and SEACells, a more sophisticated method based on a neural network model [21]. Performance of three GRN inference methods on the Kim23 dataset was assessed across a range of average metacell sizes (*k*), where a higher *k* indicates a higher degree of data aggregation. The results, shown in Fig. 5a, reveal that the utility of cell aggregation is highly dependent on the chosen GRN inference method and to a lesser degree the aggregation approach itself.

**Fig. 5.**
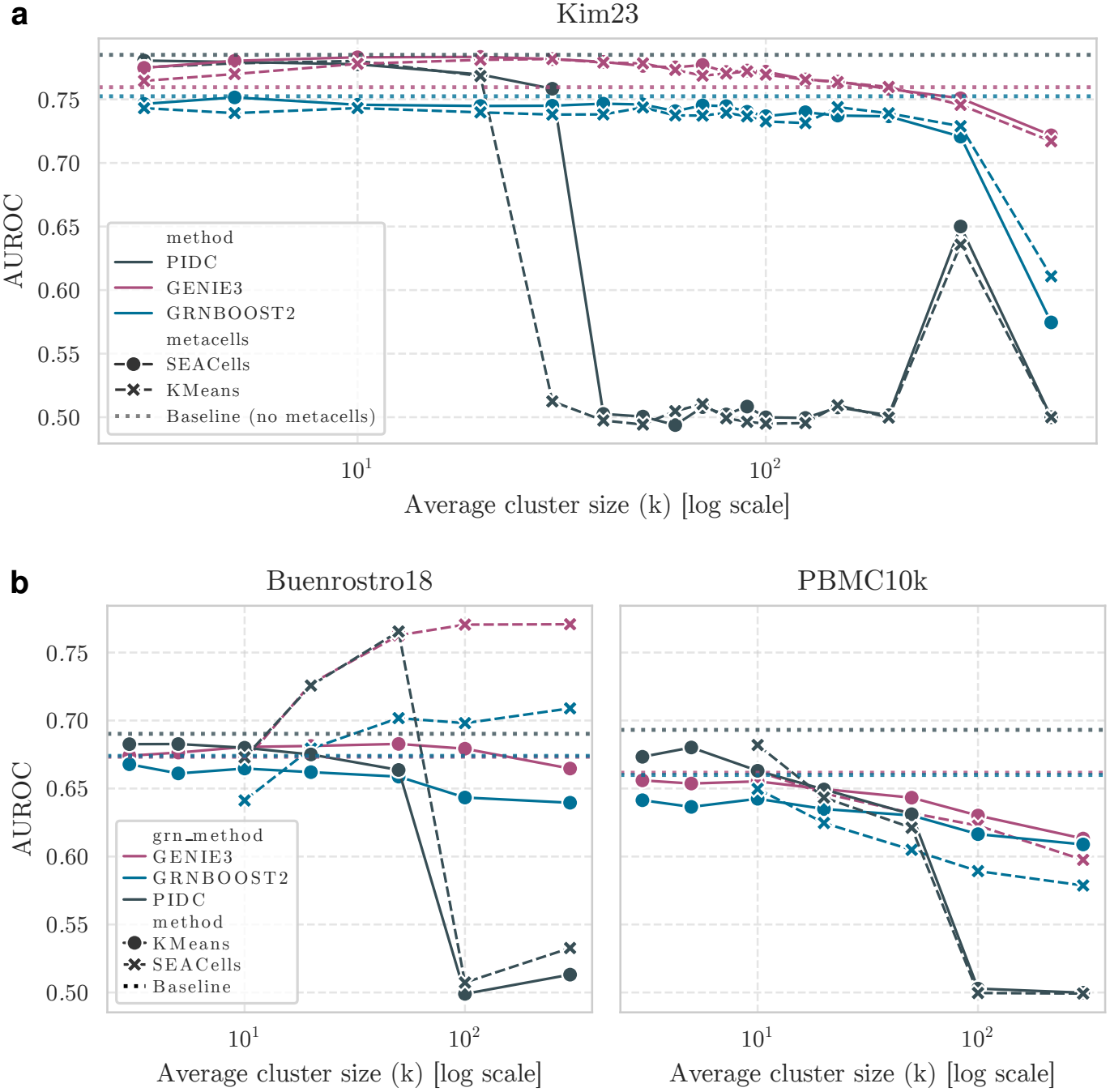
Effect of cell aggregation into metacells on GRN inference. **(a)** AUROC scores (y-axis) plotted against the average metacell size (x-axis) for three inference methods (PIDC, GENIE3 and GRNBoost2) on the Kim23 dataset. Performance is shown for two cell clustering approaches: SEACells (circles) and KMeans (crosses). Horizontal lines indicate the baseline performance for each method on the non-aggregated single-cell data. **(b)** As in (a), for the Buenrostro18 and PBMC10k datasets.

Perhaps the most striking finding is the catastrophic impact of aggregation on PIDC results. While PIDC achieved the highest baseline AUROC of all tested methods (0.785), its performance worsened with metacell generating and plummeted to near-random levels when applied to highly aggregated data, a phenomenon not observed in other methods, regardless of the aggregation approach. This suggests that the statistical information PIDC relies upon is particularly vulnerable to the loss of cell-to-cell variability introduced by aggregation. Since PIDC relies on estimating mutual information across continuous expression distributions, the metacell generation process effectively loses the natural fluctuation in gene expression that drive these estimates. As a result, the subtle nonlinear relationships that PIDC is designed to detect become indistinguishable from background variation, causing the method to collapse toward random performance. This sensitivity suggests that PIDC depends more heavily than other GRN inference tools on fine-grained single-cell heterogeneity.

Similarly, GRNBoost2 did not benefit from data aggregation. For all values of *k*, its performance on metacell data was consistently lower than its baseline AUROC of 0.752. This indicates that, like PIDC, GRNBoost2 relies on information present at the single-cell level that is lost by aggregation. In contrast, GENIE3 is the only algorithm that robustly benefits from the aggregation approach. For nearly all levels of aggregation, its performance surpassed its single-cell baseline AUROC of 0.760. This suggests that GENIE3 algorithm can effectively leverage the denoised signal present in metacell profiles to improve its predictions.

While the primary determinant of success was the inference algorithm, the choice of aggregation method also had a clear impact. Comparing the two approaches, the more sophisticated neural network-based SEACells method consistently yielded better outcomes than the standard K-Means clustering approach. This suggests that SEACells better preserves the relevant biological structure within the data during aggregation, although this comes at a higher computational cost – running time reached days for clustering into small metacells (a few cells in size) while it remained seconds for K-Means.

An additional insight from the analysis is the role of the number of metacells, *k*, particularly for GENIE3, the only method that benefited from the aggregation. As shown in Fig. 5a, the performance of both aggregation approaches increases with the degree of aggregation and peaks around an intermediate value of *k* = 50. This pattern suggests the existence of an optimal trade-off: sufficient aggregation is needed to denoise the data, but excessive aggregation may begin to obscure important biological heterogeneity, leading to a decline in accuracy. However, for PIDC and GRNBoost2, this trade-off is not observed, as any amount of aggregation proved to be detrimental. To confirm our findings and better understand the conditions under which cell aggregation acts beneficially, we extended the evaluation to two contrasting datasets: Buenrostro18, which characterizes continuous hematopoietic differentiation, and PBMC10k, composed of different types of mature immune cells. In the Buenrostro18 dataset, we observed the strongest gains from aggregation. As shown in Fig. 5b, applying SEACells aggregation led to a significant 14.5% increase in AUROC for GENIE3 (rising from 0.673 to 0.771) and a notable 5.2% increase for GRNBoost2. We hypothesize that this success is due to the continuous nature of the hematopoietic cell differentiation. On the other hand, for the PBMC10k dataset performance for all inference methods declined or stagnated as aggregation (*k*) increased. This suggests that for datasets with discrete, well-separated cell types, the “denoising” benefit of metacells is negligible. Unlike continuous trajectories, discrete clusters do not possess intermediate transition states to be smoothed. Consequently, aggregation effectively reduces sample size without adding structural information, leading to a loss of statistical power for inference methods.

The finding that is common to all three datasets is the catastrophic effect of metacell generation on PIDC performance. We attribute this to the statistical properties of mutual information estimator, which relies on distributional variance that the aggregation eliminates. For other methods, the observed discrepancies highlight that the success of cell aggregation into metacells is highly dependent on specific dataset characteristics, particularly the underlying biological heterogeneity. While pseudobulking strategies can be powerful, their usage should be carefully considered in the context of the input dataset properties.

## 4 Discussion

In summary, this study contributes to the ongoing effort to optimize gene regulatory network inference from single-cell data. The most immediately applicable result is that inference performance is much more sensitive to sequencing depth than to sample size. In low-budget scenarios, the strategy of sequencing fewer cells at high coverage consistently outperformed other approaches. We attribute this effect to the fact that deeper profiles reduce stochastic transcript dropout and better capture lowly expressed regulators, stabilizing statistical dependencies. Adding many shallow profiles instead amplifies sparsity (more zeros per gene), increases noise, and obscures the regulatory signal. It should be noted that computational downsampling is a simplification, as it does not introduce sequencing artifacts, but uniformly reduces depth or sample size. On the considered datasets, only a subset of GRN inference methods provides reliable performance. This aligns with prior benchmarks showing that tree-based and information-theoretic approaches are more robust to noise and sparsity compared to other models on real-world datasets. In particular, PIDC’s strong performance likely reflects its suitability for capturing non-linear co-variation in high-dimensional datasets. Conversely, methods such as SCODE or SINCERITIES rely on assumptions that are fragile under dropout-heavy scRNA-seq data, explaining their poor performance. Notably, we only included real scRNA-seq data. On simulated datasets that are often used in benchmarking studies, the methods that failed to prove effective in our work are better at recovering the underlying networks [5, 24].

A counter-intuitive finding of our study is that multi-omic methods, despite leveraging chromatin accessibility data and motif priors, failed to outperform expression-only baselines when evaluated against the STRING reference network. We hypothesize that this result points to a fundamental misalignment between regulatory potential and the available benchmarks, i.e. the ground truth bias. Multimodal and multi-omic inference methods enhance specificity by enforcing the constraint that an interaction must be physically plausible (i.e. TF motif must be in an accessible chromatin region). However, this constraint leads to a drastic loss of sensitivity when evaluated against the STRING database that aggregates functional associations, including indirect regulation, cofactor complexes, and downstream signalling effects that do not require a direct TF-to-promoter binding event. By enforcing strict physical constraints, multi-omic methods likely remove valid functional connections. In effect, the models are penalized by the benchmark for “correctly” removing physically implausible edges that are nonetheless recorded as functional in the gold standard. In contrast, methods like PIDC and GENIE3, which rely on non-linear statistical dependencies, are agnostic to the physical mechanism. This flexibility allows them to capture the broader “functional logic” of the gene regulatory network, resulting in significantly higher overlap with the ground truth. We therefore adhered to this established framework despite its flaws, because a comprehensive benchmark requires a universal baseline and the STRING database is widely used for this purpose. Nonetheless, we have to keep limitations of such approach in mind.

Gene regulatory networks are fundamentally functional entities: they describe the flow of information that determines cellular identity. The STRING database, by aggregating diverse lines of evidence, provides a robust approximation of this functional logic. The superior performance of expression-based methods, suggests that statistical learning on the transcriptome is currently the most effective way to reconstruct these functional dependencies. These algorithms capture the *outcomes* of regulation, the coordinated changes in gene expression, without being constrained by the static and often over-conservative definitions of binding motifs. By strictly filtering for physical evidence in open chromatin, multi-omic methods likely discard valid functional interactions that occur via indirect mechanisms or distal enhancers not linked by simple proximity rules.

This strict physical filtering is further compromised by a fundamental temporal discordance between the two modalities. Chromatin accessibility is a highly dynamic process; mammalian genes are typically expressed in short, minute-scale bursts [25] during which chromatin is transiently accessible. An ATAC-seq experiment, which represents a single snapshot of the cellular state, is statistically prone to missing these transient regulatory events. In contrast, mRNA has a median half-life of approximately 10 hours [26], effectively acting as a temporal integrator that records the history of transcriptional activity long after the chromatin has closed. Consequently, the reliance on ATAC-seq snapshots to validate regulatory potential may inherently limit sensitivity, as the “physical” door does not need to be open at the exact moment of sequencing for the functional message to persist in the cell.

This interpretation is strongly supported by external evidence from a recent geneRNIB study [27]. Unlike our work, which relied on database interactions, geneRNIB benchmarked methods using perturbation data, widely considered the gold standard for *causal* regulatory inference. Three methods from our work, namely GRNBoost2, SCENIC+ and CellOracle were included in the geneRNIB framework and in the final classification GRNBoost2 proved to be the most accurate method in terms of performance metrics and also the most computationally effective. The fact that GRNBoost2 performs best across two distinct benchmarking paradigms: our functional evaluation using STRING and geneRNIB’s causal evaluation, corroborates our findings. It confirms that transcriptomic signal alone can provide a more accurate reconstruction of global gene regulatory networks than complex multi-omic integration.

Finally, we observed that aggregation of cells into metacells does not lead to consistent improvement. In our benchmark, metacells improved GENIE3 performance for some datasets with continuous trajectories (Buenrostro18, Kim23) but reduced performance for discrete populations such as PBMCs. Possibly, trajectory datasets benefit from averaging because it reduces stochastic noise without collapsing distinct states. In contrast, for discrete datasets, metacells can obscure meaningful differences between cell types. Moreover, the impact on accuracy is highly method-specific, with PIDC’s collapse under metacells being a prominent example that likely arises because aggregation alters the marginal distributions that this approach depends on. Our results underline that metacells are not universally advantageous and should be applied cautiously.

## 5 Conclusions

Our results show that for the specific task of gene regulatory network inference from single-cell sequencing data, the quality of expression profiles (sequencing depth) should be prioritized over the quantity of observations (number of cells). Statistical inference methods, whether based on mutual information or variance reduction, rely on detecting covariation between regulators and targets. Shallow sequencing exacerbates technical dropout, which effectively obscures these dependencies. In practice, having a limited sequencing budget, experiments focusing on GRN reconstruction should allocate as much sequencing depth per cell as feasible.

The limited performance of GRN inference methods using multi-omic data (scATAC-seq) highlights the complexity of bridging physical chromatin accessibility data with functional regulatory logic. While multi-omic and motif-informed strategies may still hold promise for identifying a small subset of biologically plausible high-confidence edges, they do not achieve competitive performance in comprehensive benchmarks. Their utility may lie in downstream, mechanism-oriented analyses rather than in recovering global GRN structure. However, in the context of recovering functionally defined regulatory networks, expression-based statistical methods remain the most effective approach.

To conclude, our observations offer practical reference points for single-cell experiment design and further development of computational methods for GRN inference.

## Data availability

The analysis scripts and datasets supporting the conclusions of this article are available in the GitHub repository, https://github.com/szysztof17/GRN-inference. All primary datasets (hHep, Kim23, Buenrostro18, PBMC10k) are publicly available from their original sources.

## Supplementary information

Not applicable.

## Acknowledgements

Not applicable.

## Authors’ contributions

AJ conceptualized the study. KŁ performed the computational analyses. KŁ and AJ interpreted the results and wrote the manuscript. All authors read and approved the final manuscript.

## Ethics declarations

### Ethics approval and consent to participate

Not applicable.

### Consent for publication

Not applicable.

